# A framework for performance validation in video-based computer vision platforms for home-cage research

**DOI:** 10.64898/2026.11.30.769778

**Authors:** Laura R. Schaevitz, Kaitlyn E. Gilland, Juan P. Oberhauser, Jared L. Ostmeyer, Manny E. Ruidiaz, Christopher A. Fuhrman, Natalie A. Bratcher-Petersen

**Affiliations:** TLR Ventures, Redwood City, CA 94065, USA; The Jackson Laboratory, Bar Harbor, ME 04609, USA

**Author notes:** Correspondence to Laura R. Schaevitz.

## Abstract

Video-based home-cage research platforms are increasingly used at scale in biomedical research, yet standardized approaches for analytical validation of these platforms and performance reporting have not been established. Performance is commonly reported using component-level metrics such as accuracy and F1 score for individual tasks including mouse detection, identification, and behavioral classification. While informative for performance of the individual algorithms, these metrics do not directly quantify the end-to-end reliability of the biological measurements the complete pipeline produces. As these platforms are increasingly used to support biological discovery and preclinical decision-making, this disconnect becomes more consequential: researchers may unknowingly apply platforms outside their intended operating conditions, increasing the risk of inaccurate or misleading results.

We present a framework for analytical validation of video-based home-cage research platforms built on three principles for corpus construction (demonstrable coverage of intended operating conditions, a deliberate difficulty distribution, and dense temporal annotation) and two performance reporting standards adapted from biomedical assay validation (R^2^ and β) and end-to-end accuracy. We implement the framework through LENS – the Longitudinal End-to-end aNnotated Standard – a prospectively collected, stratified ground-truth corpus developed to analytically validate the JAX Envision platform. In a pharmacological challenge study, we demonstrate that a pipeline selected using LENS showed fewer false-positive classifications, lower measurement variability, and greater statistical power than the one selected on component-level metrics alone. These standards enable technology developers to comprehensively validate their platforms and end users to assess whether a platform is fit for its intended application.

## INTRODUCTION

### The Problem

Video-based home-cage research platforms are increasingly used at scale to answer foundational biological questions and drive discovery of novel medicines. Commercial and open-source platforms have proliferated^1,2^, yet rigorous standardized approaches for their analytical validation and performance reporting have not been established.

Current validation practices emphasize the performance of individual computational components. Developers typically report precision, recall, accuracy, and F1 score for tasks including detection, identification, tracking, and behavioral classification^3,4,5^. These metrics are valuable for evaluating individual algorithms, but they do not establish the end-to-end analytical validity of the measurements the complete platform produces. Furthermore, they describe performance under the conditions represented in the training and validation datasets, which may not span the full range of operating conditions encountered in a working vivarium.

Without comprehensive analytical validation by the technology developer, the burden of evaluating performance shifts to the end user. Researchers may unknowingly deploy a platform under conditions for which its performance has not been established. This is the equivalent of using a pipette that has not been calibrated. The output looks plausible and nothing signals the error.

### Why Now?

The urgency for standards has grown as these platforms transition from exploratory to decisional use. Early deployments asked whether home-cage research platforms could detect signals of disease with sufficient sensitivity to deconvolute biological mechanisms^6,7^. Imprecise measurements are arguably more tolerable because conclusions are hypothesis-generating rather than definitive. That use case is giving way to a decisional one. Data from these platforms are increasingly used as part of the evidence package in go/no-go decisions in drug discovery programs and as the basis for published scientific claims about mechanism and effect^8,9,10^. At that level of consequence, the absence of rigorous prospective analytical validation and transparent performance reporting is no longer acceptable.

This transition has a parallel in clinical research. As biomarkers moved from hypothesis generation toward decision-grade endpoints, the field developed analytical validation frameworks that established standards for characterizing precision, accuracy, linearity, reproducibility, and fitness for purpose. Before informing clinical decisions, biomarkers must meet these standards^11,12,13^. Home-cage research platforms are at that same inflection point.

While the standard is lower than that for clinical decisions, the principle applies that the rigor of analytical validation should match the consequence of the decisions the data will support.

### The Gap

In iterating on Envision performance, we encountered two challenges that existing validation approaches could not resolve and that we believe are common to any video-based home-cage research platform.

The first challenge was corpus design. Analytical validation is only as comprehensive as the corpus on which it is based. Without a principled framework for determining which operating conditions, biological scenarios, and behavioral edge cases to represent, we repeatedly encountered failure modes only after they emerged during real-world deployment. The most challenging arose from behavioral edge cases: rare postures, transitions, and interactions that were difficult to anticipate and yet occurred routinely in studies (e.g. a sleeping mouse positioned beneath a lixit appearing indistinguishable from a drinking mouse.) The result was a reactive cycle of failure, discovery, and correction. These observations motivated the analytical validation corpus construction principles described in this paper.

The second challenge was performance reporting. Classification metrics treat each labeled time point as independent, masking systematic biases that become apparent only when predictions are evaluated longitudinally. Additionally, in a multi-component platform where detection, identification, and behavioral classification operate sequentially, errors propagate across stages in ways that component-level metrics alone cannot predict. These limitations became apparent when performance observed during live studies consistently fell short of what component-level classifier metrics led us to expect. These observations motivated the performance reporting standards described in this paper.

Here we describe the principles underlying LENS (Longitudinal End-to-end aNnotated Standard), a prospectively collected ground-truth corpus for the analytical validation of Envision, designed to ensure systematic representation of deployment conditions. We present an analytical performance reporting framework that complements traditional classification benchmarks with end-to-end measurement performance metrics. Finally, in a pharmacological challenge study, we demonstrate that applying these principles improves measurement fidelity and statistical power. We propose the corpus construction and analytical validation frameworks as a foundation for minimum performance reporting standards for video-based home-cage research platforms.

## RESULTS

### Corpus design: Principles and instantiation in LENS

The three principles below address the fundamental challenge of designing an analytical validation corpus that adequately represents intended operating conditions. Together, these principles form the foundation of LENS.

#### Principle 1: Demonstrable coverage

Corpus completeness should be defined by empirically verifiable coverage across the deployment space rather than by total data volume. A large corpus that overrepresents easy, common conditions while underrepresenting rare or challenging ones will systematically overestimate real-world performance — regardless of size^14,15^. Coverage targets should therefore be derived from a stratification matrix that enumerates the conditions under which the platform will be used, not set independently of it. A corpus of 10,000 clips sampling only three of ninety conditions is less complete — in the sense that matters for measurement performance in real-world deployment— than a corpus of 1,000 clips with verified representation across all combinations. Corpus size is an output of the coverage requirement, not an input to it.

For video-based home-cage research platforms, the minimum stratification axes are animal characteristics (e.g. coat color, age, sex, and size), environmental configurations (e.g. bedding type, enrichment objects, nesting materials, food supplements), optical conditions (light intensity, light type, focus), and operational conditions (facility). Each combination of conditions requires minimum representation in the corpus before coverage can be considered complete.

#### Principle 2: Difficulty distribution

The composition of the corpus must reflect the anticipated distribution of conditions under which the platform will be operated. Because unambiguous, well-lit, single-animal examples are easiest to collect and annotate, they may dominate corpora assembled without explicit difficulty targeting.

We propose a tiered difficulty composition target: approximately 50–60% typical examples representing common, unambiguous scenarios that reflect standard experimental conditions; 30– 40% challenging scenarios including partial or full occlusions, rapid behavioral transitions, and visually confusable behaviors; and 10% edge cases representing rare but not unexpected scenarios that define the platform’s operational boundaries.

#### Principle 3: Dense temporal annotation

We advocate for dense temporal annotation – labeling of every time unit (e.g. frame or second) within a longer continuous clip – rather than sparse sampling. Sparse annotation, in which individual frames or short segments are sampled for labeling, is efficient but blind to behavior’s temporal nature. It often does not capture behavioral transitions, bout durations, or the proportion of time spent in ambiguous or transitional states. Ambiguous and transitional states make up a significant portion of time and are precisely the conditions that distinguish acceptable from high-quality algorithms. Dense annotation ensures that the corpus reflects the full natural structure of behavior; if the corpus is constructed correctly, these ambiguous and transitional moments are represented in the corpus at approximately the frequency they occur in real use, producing a ground truth that honestly reflects the difficulty of the task rather than an idealized version of it.

Together, these three principles define the essential design requirements for an analytical validation corpus capable of adequately characterizing end-to-end measurement performance.

#### LENS design

LENS was constructed prospectively using the stratification-first approach described, with data collected across 17 studies, 4 independent vivarium facilities, 62 cages, and 178 individual mice over a 12-month period (April 2025 – April 2026). The corpus currently comprises 318 minutes of densely annotated one-minute segments and is actively maintained and expanded. Videos were drawn exclusively from routine studies in working vivaria, so the corpus captures incidental variability such as soiled bedding, accumulated nesting material, lighting differences across racks and facilities, and mice across different states of activity and health.

The stratification matrix was defined across five axes, selected to represent key sources of variability within the intended operating conditions of the platform: coat color (white, black, brown/agouti, mixed-color within a cage), bedding type (aspen blend, aspen chip, corn cob, and ALPHA-dri), enrichment configuration (“no enrichment”, “nesting enrichment” including nestlets and shredded paper, and “other enrichment” including wooden blocks and supportive care (gel cups)), light cycle (day, night), and group size (2 or 3 mice per cage). Figure 1A shows the pairwise coverage matrix across all five axes, with color intensity reflecting the total minutes of labeled data available for each condition combination. Of the 88 specified condition combinations, 80 are currently represented in LENS. The 8 remaining combinations are actively targeted for inclusion in ongoing collection.

**Figure 1.**
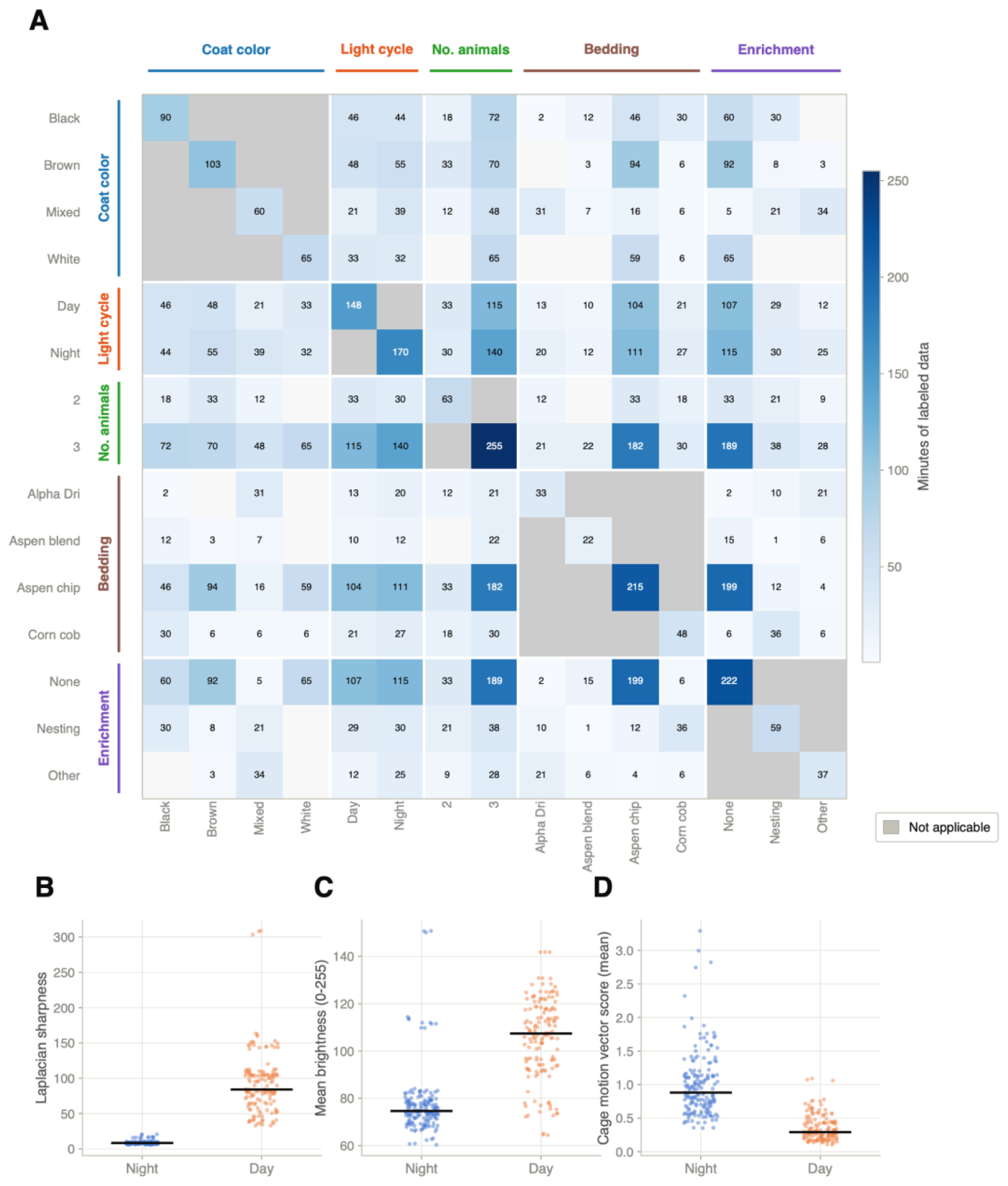
Cage and recording configuration attributes across LENS. (A) Co-occurrence matrix of five metadata categories describing the labeled minutes: coat color (black, brown, mixed, white), light cycle (day, night), number of animals per cage (2, 3), bedding type (Alpha Dri, Aspen blend, Aspen chip, Corn cob), and enrichment (none, nesting, other). Each cell reports the number of labeled minutes sharing both attribute values, color-scaled by minute count (colorbar, right); cells comparing two values within the same category are not applicable (gray) and excluded. Row and column groupings are labeled and color-coded by category. (B–D) Strip plots of per-minute image-quality and motion metrics, grouped by light cycle (night, day): (B) Laplacian sharpness, (C) mean brightness (0–255), and (D) mean cage motion vector score. Each point is one labeled minute; horizontal black bars mark the within-group median.

Beyond these categorical conditions, vivarium environments also vary in ways that may affect measurement performance. Figures 1B and 1C show the distribution of image sharpness and brightness represented in LENS shown separately for light and dark cycles to reflect the substantial effect of lighting on both optical properties. To sample across behavioral activity states without requiring manual review of individual clips, clips were selected across the full range of total frame-to-frame motion (Figure 1D), a proxy for aggregate cage activity that ranges from near-zero when mice are inactive to higher values during periods of greater activity.

Animal body weight ranged from approximately 15 g to more than 40 g, capturing a broad range of body sizes. Together, these distributions demonstrate that LENS captures not only the categorical diversity of intended operating conditions but also the continuous variability in image quality and mouse state encountered during routine use. Collectively, these characteristics establish LENS as an analytical validation corpus designed to characterize measurement performance across representative deployment conditions rather than optimize performance on a narrowly defined benchmark dataset.

### Performance reporting standards

Researchers using platforms like Envision work with data summarized over minutes, hours, or days and evaluate a single result per animal. Conventional analytical validation methods do not reflect either. First, classification metrics such as precision, recall, accuracy, and F1 score^16,17^ assess performance for each second independently, even though behavior is continuous (a mouse’s behavior one second is correlated to what it was doing the second before^18^). Measuring performance against seconds in isolation can hide consistent over- or under-counting. Second, video-based home cage platforms are typically pipelines of components (e.g. detection, identification, and behavioral classification^3,19^) that are evaluated independently, whereas the researcher receives one result per animal in which every component’s errors are combined. To address the first limitation, we use linear concordance (R² and β), which evaluates how well the amount of behavior measured per minute matches ground truth. To address the second, we define end-to-end accuracy.

#### Report linear concordance (R² and β)

Two questions determine whether a home-cage research platform is fit for its intended scientific application: 1) whether the platform accurately quantifies the amount of behavior occurring and 2) whether it can reliably preserve meaningful differences between experimental groups. Both depend on accurately quantifying the amount of a behavior over time. Linear concordance addresses both requirements. To evaluate these properties, we compare, for each mouse and each minute, the percentage of time assigned to a behavior with the percentage of human-labeled ground truth and report R² and β^20^. Figure 2A demonstrates how noise lowers R² and bias lowers β, from a perfect measurement to complete signal loss.

**Figure 2.**
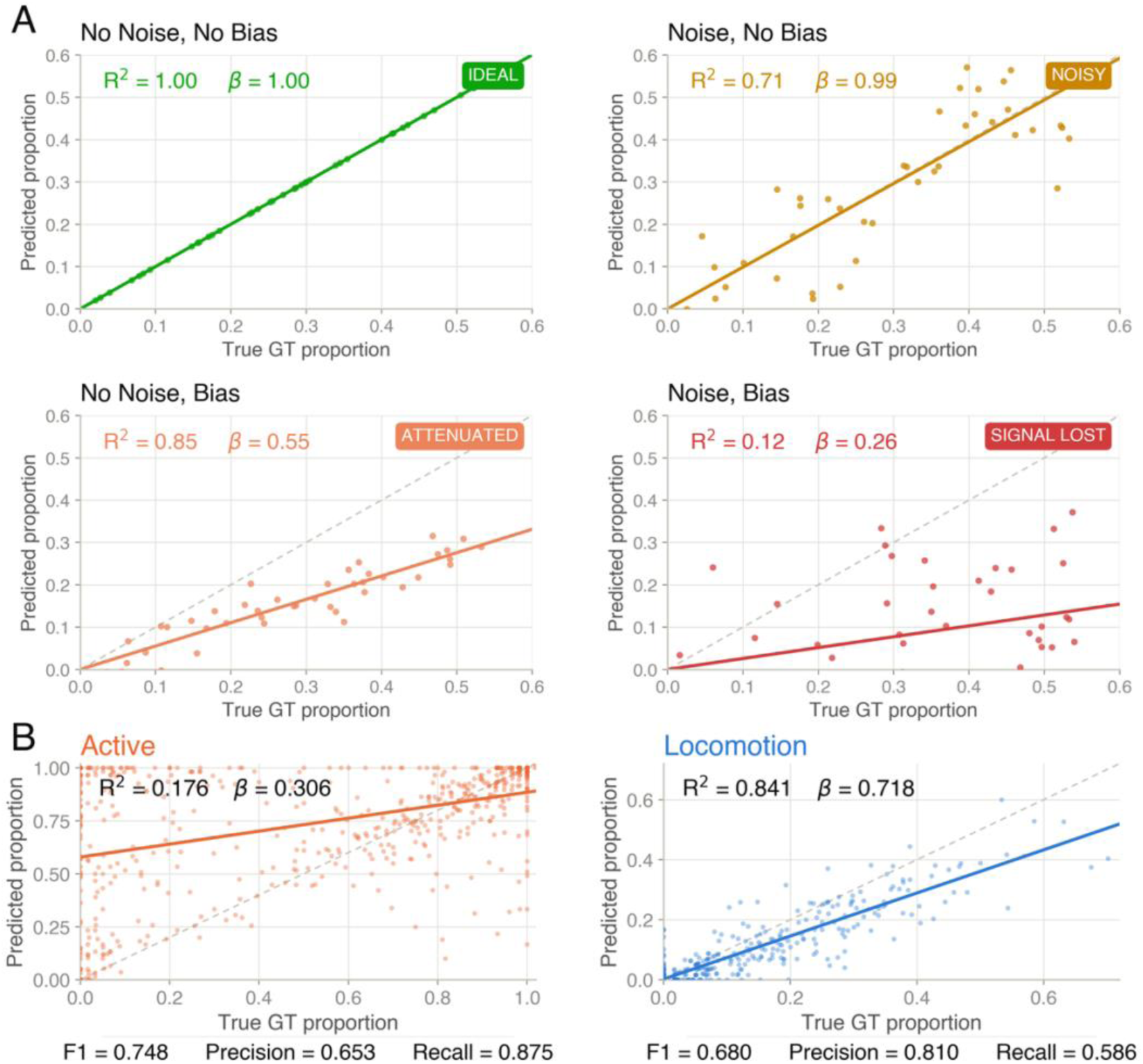
Linear concordance as a complement to classification metrics. **(A)** Schematic illustrating four regimes defined by the presence or absence of noise and bias in classifier output, plotted as predicted vs. true behavioral proportion. β (the regression slope) reflects the fraction of true signal surviving into predictions; R² reflects the proportion of true variance captured by the classifier. The dashed line indicates a perfect classifier (y = x). *No Noise, No Bias* (“Ideal”): predictions fall exactly on y = x — no signal lost, no noise added. *Noise, No Bias* (“Noisy”): the slope is correct (β ≈ 1) but scatter is wide, so classifier noise reduces statistical power without introducing systematic error. *No Noise, Bias* (“Attenuated”): the slope is shallower than y = x with little scatter, so true treatment effects are systematically compressed (here, by roughly 45%). *Noise, Bias* (“Signal Lost”): both bias and noise are present, producing a flat, scattered cloud in which treatment effects become undetectable. **(B)** Linear concordance for two representative behaviors, Active and Locomotion, computed on real analytical-validation data, regressed at 1-minute resolution across n = 597 animal-minutes with ≥5 s of annotated ground truth per minute. F1, Precision, and Recall are second-level classification metrics; R² and β are minute-level regression metrics computed on the same predictions.

R² addresses the first question. It describes how consistently the measurements track the true amount of that behavior. Values near 1 indicate that differences in ground truth behavior are consistently reflected in the system-generated measurements, whereas lower values indicate greater variability around that relationship. Lower R² indicates noise that can hide real differences between animals or groups (Figure 2A, compare left and right columns).

β describes whether the measurements preserve the magnitude of differences in behavior. A β of 1.0 indicates that a difference observed in ground truth is preserved at the same magnitude in the system-generated measurement, whereas β < 1.0 indicates compression of that difference. For example, if β = 0.5, a 20% difference in ground-truth behavior would be represented as an approximately 10% difference. This compression can reduce the measured separation between experimental groups and, depending on measurement variability, may reduce statistical power (Figure 2A, compare top and bottom rows).

Figure 2B illustrates these concepts using data from an early candidate algorithm evaluated against LENS. % Active and % Locomotion have similar F1 scores (0.748 and 0.680 respectively). % Active shows R² = 0.176 and β = 0.306, indicating a weak linear relationship with ground truth and substantial compression of the measured behavioral range. % Locomotion, despite its lower F1-score, shows R² = 0.841, β = 0.718, indicating a substantially stronger relationship with ground truth and better preservation of differences. F1-score captures per-second classification accuracy; R² and β characterize fidelity at one-minute resolution.

#### Report end-to-end performance

End-to-end performance should be evaluated on a densely annotated corpus designed according to the principles above for the platform being analytically validated. Each second is scored against ground truth across all components jointly, such that a second counts as correct only if every component’s output is correct (e.g. detection, identification, and behavioral classification). End-to-end accuracy is the percentage of correct seconds and, reported alongside component-level metrics, provides researchers a direct estimate of the performance to expect from the complete platform.

#### LENS performance characterization

LENS contains more than 300,000 human-annotated behavioral labels at one-second resolution and approximately 1.5 million annotated video frames with mouse bounding boxes and individual identity labels, enabling performance to be evaluated at both the component and complete-platform levels.

Behavioral classification was evaluated at one-minute resolution and independently of identification, so that identity errors did not affect R^2^ and β. Across behaviors, R^2^ ranged from 0.811 to 0.874 and β from 0.656 to 0.908 (Table 1). Detection accuracy was 88.99%, reflecting the proportion of mouse-seconds for which a correct bounding box was assigned. Individual identity accuracy was 88.82%, reflecting correct assignment of detections to the appropriate mouse within the cage. When all pipeline components–detection, identification, and behavioral classification–operated together on raw video, end-to-end accuracy was 80.73%.

**Table 1:**
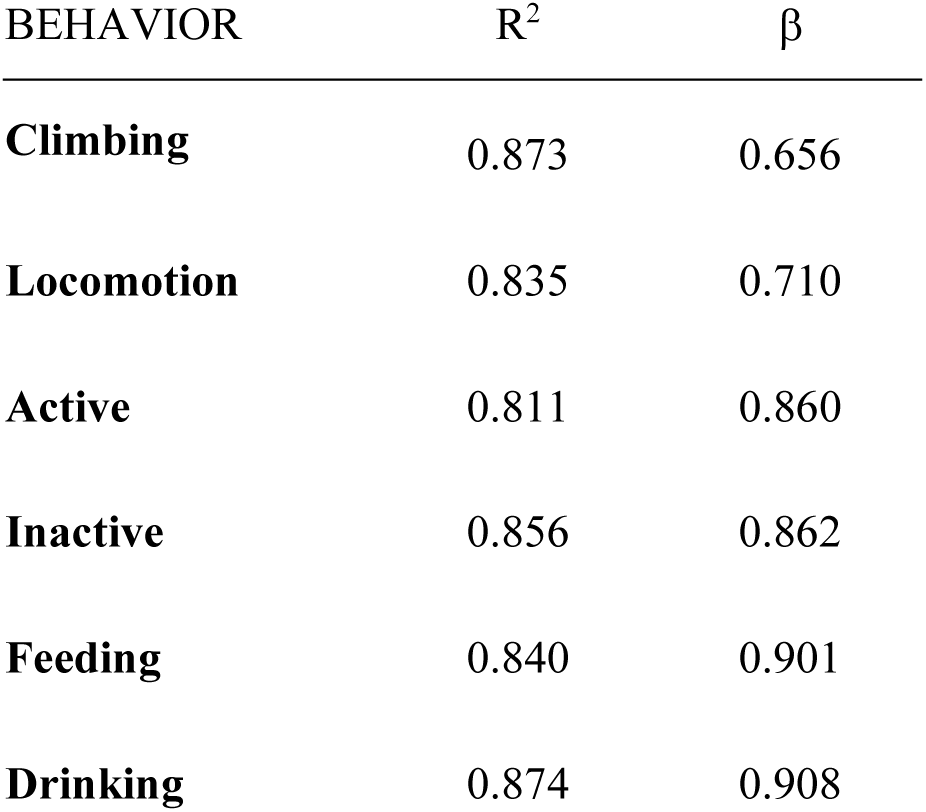
Behavioral classifier performance on LENS validation data.

These figures reflect a wide range of operating conditions and behavioral complexity represented in LENS. Occlusion can affect detection and identification when an animal is partially or fully obscured and frequent behavioral transitions can increase classification difficulty. Full occlusion of an animal occurred in 0.80% of annotated seconds (e.g. mice are hidden beneath nesting material or by other mice). Mice underwent an average of 5.83 behavioral transitions per mouse-minute, with 21.8% of individual mouse-minutes containing more than 10 state transitions. By deliberately including these challenging conditions rather than excluding them from evaluation, LENS provides a more representative characterization of analytical performance under the conditions in which the platform is intended to operate.

### Case study: Effect of LENS-guided validation on scientific signal quality

LPS-induced inflammation was selected because a single injection produces a marked, reproducible change in health status, with behavioral responses previously detected in the home-cage^21^. To determine whether differences in analytical performance translate into meaningful differences in experimental measurements, we processed the same raw video from a lipopolysaccharide (LPS)-induced inflammatory response study with two versions of the analysis pipeline. The first was selected and optimized based on component-level classification metrics (hereafter, the component-level pipeline), with detection, identification, and behavioral classification evaluated independently. The second was selected and optimized using LENS (hereafter, the LENS-guided pipeline), incorporating measurement fidelity (R² and β) and end-to-end performance. Because both pipelines processed identical video, differences in the resulting measurements reflect differences in analytical performance rather than differences in the biological experiment.

The study included both uniform- and mixed-treatment cages. In uniform-treatment cages, all three socially housed mice received the same treatment (vehicle or LPS). In mixed-treatment cages, one of three socially housed mice received LPS, while the other two received vehicle, creating a cage in which treated and untreated animals were measured simultaneously. Although mixed-treatment housing is not standard for our experiments, it was included here to provide a stringent test of individual-level measurement performance. Specifically, the design challenged the platform to maintain animal identity and accurately quantify the behavior of an individual LPS-treated mouse in the presence of untreated cage mates exhibiting different behavioral states. We report results for two behaviors, climbing and locomotion as examples.

#### Climbing: Reduction of false positive classifications

Prior to treatment, mean climbing rates were approximately 2.2-fold higher under component-level pipeline than under LENS-guided pipeline across experimental groups (Figure 3). Evaluation against LENS indicated that the higher estimates were associated with false-positive classification of behaviors sharing visual features with climbing, including rearing near the food hopper and resting in contact with cage walls. Because LENS represents these postures, the LENS-guided pipeline reduced false-positive classifications and produced lower baseline climbing estimates.

**Figure 3.**
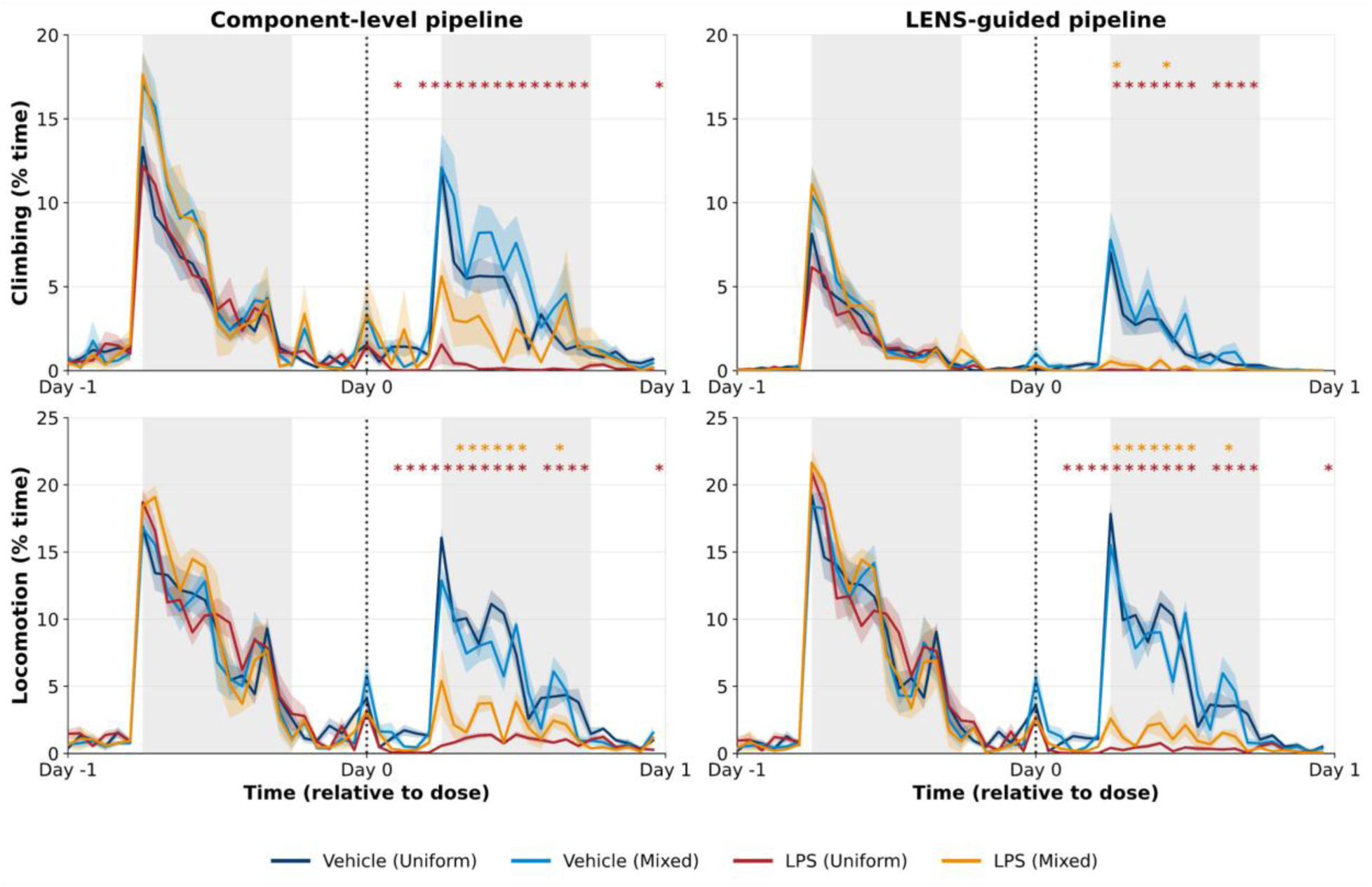
LPS-induced sickness behavior is captured by both pipeline versions. Hourly mean ± SEM percent time spent climbing (top row) and in locomotion (bottom row) across the 24 h preceding and 24 h following LPS or vehicle administration (dotted vertical line, Day 0), for the component-level pipeline (left column) and LENS-guided pipeline (right column). Each panel shows four groups: vehicle-treated animals housed in uniform-treatment cages (Vehicle, navy) and mixed-treatment cages (Vehicle, mixed, light blue), and LPS-treated animals housed in uniform-treatment cages (LPS, maroon) and mixed-treatment cages (LPS, mixed, orange). Shaded gray regions indicate the dark (active) phase (18:00–06:00); shaded ribbons around each line represent ± SEM. Asterisks above each panel mark hours during the post-treatment day at which LPS and vehicle groups differed significantly (Welch’s t-test, Benjamini-Hochberg FDR-corrected within dark and light phases separately, p < 0.05): maroon asterisks indicate LPS (all) vs. Vehicle (all); orange asterisks indicate LPS (mixed) vs. Vehicle (mixed).

Following LPS administration, both pipelines measured significant suppression of climbing in the uniform-treatment LPS cages relative to uniform-treatment vehicle controls across the dark cycle (linear mixed model, group × period interaction; component-level: β = −2.578, p < 0.001; LENS-guided: β = −0.922, p < 0.001; Table 2). However, differences between pipelines remained evident in the amount of residual climbing measured after treatment. During the first post-treatment dark cycle, LPS-treated mice in the uniform-treatment cages showed ∼11-fold higher residual climbing of 0.26 ± 0.33% in the component-level pipeline (0.26 ± 0.33% vs. 0.02 ± 0.02%; Table 3).

**Table 2:**
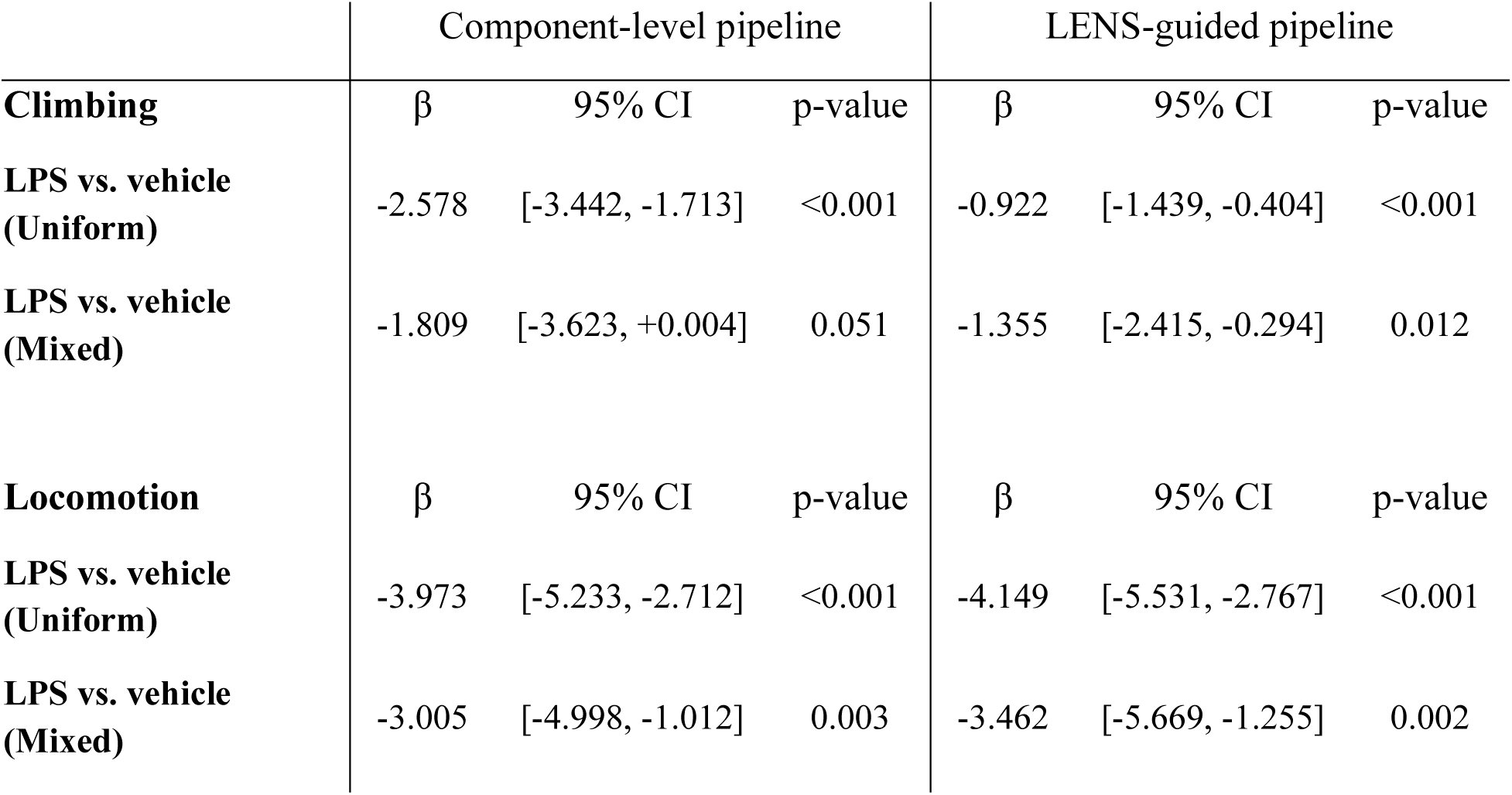
Linear mixed-model analysis of LPS-associated behavioral changes. Values represent the group × period interaction from a linear mixed model (value ∼ group × period + (1|animal)) fitted to hourly per-mouse observations 24 hours before and 24 hours after LPS administration. A negative β indicates a greater decrease from pre- to post-treatment in the LPS group than in the vehicle group. β, regression coefficient; CI, confidence interval. Uniform-treatment cages contained three mice receiving the same treatment (vehicle or LPS); mixed-treatment cages contained one LPS-treated mouse housed with two vehicle-treated mice. n = 9 mice per group in uniform-treatment cages; in mixed-treatment cages, n = 3 LPS-treated and 6 vehicle-treated mice.

|  | Component-level pipeline |  |  | LENS-guided pipeline |  |  |
|---|---|---|---|---|---|---|
| **Climbing** | β | 95% CI | p-value | β | 95% CI | p-value |
| **LPS vs. vehicle (Uniform)** | -2.578 | [-3.442, -1.713] | <0.001 | -0.922 | [-1.439, -0.404] | <0.001 |
| **LPS vs. vehicle (Mixed)** | -1.809 | [-3.623, +0.004] | 0.051 | -1.355 | [-2.415, -0.294] | 0.012 |
| **Locomotion** | β | 95% CI | p-value | β | 95% CI | p-value |
| **LPS vs. vehicle (Uniform)** | -3.973 | [-5.233, -2.712] | <0.001 | -4.149 | [-5.531, -2.767] | <0.001 |
| **LPS vs. vehicle (Mixed)** | -3.005 | [-4.998, -1.012] | 0.003 | -3.462 | [-5.669, -1.255] | 0.002 |

**Table 3:** Post-treatment dark-cycle behavior and estimated sample size by pipeline. Values are mean ± SD of per-mouse means across post-treatment dark-cycle hours. Cohen’s *d* is the absolute difference in group means divided by the pooled SD. N is the estimated sample size for 80% power at α = 0.05 (two-sample t-test, Lehr’s approximation); N ≤ 2 indicates an effect size too large for the approximation to give an informative estimate. n = 9 mice per group in uniform-treatment cages; in mixed-treatment cages, n = 3 LPS-treated and 6 vehicle-treated mice.

|  | Component-level pipeline |  |  |  | LENS-guided pipeline |  |  |  |
|---|---|---|---|---|---|---|---|---|
| **Climbing** | Vehicle | LPS | d | N | Vehicle | LPS | d | N |
| **LPS vs. vehicle (Uniform)** | 4.52 ± 1.21% | 0.26 ± 0.33% | 4.80 | ≤2 | 2.09 ± 1.13% | 0.02 ± 0.02% | 2.58 | 3 |
| **LPS vs. vehicle (Mixed)** | 6.29 ± 2.54% | 2.50 ± 1.04% | 1.71 | 6 | 2.65 ± 1.36% | 0.20 ± 0.18% | 2.12 | 4 |
| **Locomotion** | Vehicle | LPS | d | N | Vehicle | LPS | d | N |
| **LPS vs. vehicle (Uniform)** | 7.68 ± 1.01% | 1.00 ± 0.16% | 9.22 | ≤2 | 7.52 ± 1.12% | 0.37 ± 0.16% | 8.97 | ≤2 |
| **LPS vs. vehicle (Mixed)** | 6.69 ± 0.99% | 2.48 ± 1.31% | 3.86 | 2 | 7.17 ± 1.29% | 1.37 ± 0.24% | 5.30 | ≤2 |

The difference was most apparent in the mixed-treatment cages. In the component-level pipeline, the difference between the single LPS-treated mouse and its vehicle-treated cage-mates did not reach statistical significance (group × period interaction: β = −1.809, 95% CI [−3.623, +0.004], p = 0.051), and no individual dark-cycle hours reached significance in post-hoc comparisons. In the LENS-guided pipeline, the same comparison was statistically significant (β = −1.355, 95% CI [−2.415, −0.294], p = 0.012), with 2 dark-cycle hours reaching significance.

The difference in statistical detectability between pipelines also had implications for study efficiency. Based on the observed effect size and variability in the mixed-treatment comparison, the estimated sample size required to achieve 80% power at α = 0.05 in the dark cycle was N = 6 mice per group for the component-level pipeline compared with N = 4 per group for the LENS-guided pipeline (Table 3), a 33% reduction in the estimated sample size needed to detect the treatment-associated difference.

#### Locomotion: Precision in mixed cages without loss of sensitivity in homogeneous cages

Unlike climbing, % locomotion was similar between pipelines prior to treatment across all experimental groups (dark cycle, vehicle: 9.78 ± 2.17% vs. 10.10 ± 2.14%; LPS: 10.34 ± 1.25% vs. 10.58 ± 1.55%; Figure 3). Both pipelines measured robust LPS-associated suppression of locomotion in uniform-treatment cages across the dark cycle (linear mixed model, group × period interaction; component-level: β = −3.973, p < 0.001; LENS-guided: β = −4.149, p < 0.001; Table 2), with 11 of 12 dark-cycle hours and 5 of 12 light-cycle hours reaching significance.

The distinction between pipelines was apparent in the mixed-treatment cages. Both pipelines measured significant locomotion suppression in the single LPS-treated mouse relative to its vehicle-treated cage-mates (component-level: β = −3.005, p = 0.003; LENS-guided: β = −3.462, p = 0.002), and the LENS-guided pipeline identified one additional significant dark-cycle hour (8 vs. 7 of 12). The variability of the resulting measurements differed substantially. Post-treatment dark-cycle locomotion among LPS-treated mice in mixed-treatment cages (n = 3) had a standard deviation of 1.31% in the component-level pipeline compared with 0.24% in the LENS-guided pipeline – a 5.5-fold reduction in observed variability. Mean locomotion was 2.48% vs. 1.37%, respectively (Table 3).

## DISCUSSION

Video-based research platforms are rapidly transitioning from exploratory tools to platforms used to support decisions in fundamental biology and drug discovery. This transition creates an obligation the field has not yet fully addressed: to define what constitutes adequate analytical validation of these platforms and to provide developers and end users with the information needed to determine whether a measurement is fit for its intended use. The framework for validation corpus design and analytical performance reporting presented here is intended to address that need.

Transitioning from exploratory tools to decision-supporting platforms requires a principled approach to establishing that the validation corpus represents the conditions under which the platform is intended to operate and the performance metrics that characterize the reliability of the resulting measurements. Numerous studies have demonstrated that home-cage research platforms capture established biology, including circadian disruption, pharmacological responses, and disease-associated phenotypes^22,23,24,25^. Detecting expected biological differences has often served as evidence of validity, whereas analytical validation should come first. Validity is established first so that observed biological differences, or their absence, can be interpreted with confidence. Baran et al.^26^ established the broader rationale for analytical validation of digital in vivo measures; the framework presented here extends that foundation by defining practical principles for validation corpus design and analytical performance reporting that can be implemented by technology developers and evaluated by end users.

The LPS case study demonstrates how differences in analytical performance can propagate into experimental results. The LENS-guided pipeline did not create a biological signal where none existed; rather, it changed how faithfully and precisely the underlying behavior was measured. In the uniform-treatment comparisons, where LPS produced large behavioral differences across all cage mates, both pipelines supported the same experimental conclusions. Differences became more consequential under the more stringent mixed-treatment condition, where the platform was required to maintain individual-level measurement fidelity among cage mates exhibiting substantially different behavioral states.

The two behaviors illustrate distinct consequences of analytical performance. For climbing, evaluation with LENS identified false-positive classifications of behaviors that are visually confusable with climbing. Reducing false-positives lowered baseline and residual climbing estimates and improved the separation between LPS-treated and vehicle-treated mice. In the mixed-treatment comparison, this difference in measurement performance corresponded to a change from p = 0.051 to p = 0.012, with an estimated sample-size requirement of six versus four mice per group. For locomotion, the principal difference was measurement precision. The standard deviation among LPS-treated mice in mixed-treatment cages was 5.5-fold lower in the LENS-guided pipeline. Identification and classification errors compound when cage mates differ in behavioral state, and the reduced variability is consistent with end-to-end evaluation addressing this, although the present study does not isolate the exact source.

These improvements are most important in complex experimental settings when biological effects are subtle or heterogeneous across individuals, or when experiments place greater demands on individual-level measurement, such as in studies where disease onset or treatment response varies between animals. Greater measurement fidelity and precision can increase statistical detectability and confidence in the interpretation of experimental differences. Where supported by the observed effect size and variability, greater measurement fidelity can also reduce the number of animals needed to achieve adequate statistical power. Analytical validation therefore has consequences beyond technical performance; it also provides a foundation for more informed and efficient experimental decisions.

For researchers evaluating or currently using home-cage research platforms, these results point to three practical questions worth asking. First, are the conditions relevant to your study represented in the validation corpus? Factors such as coat color, housing configuration, enrichment, and lighting can affect measurement performance in ways that aggregate metrics may obscure. If relevant operating conditions are not represented, analytical performance under those conditions has not been established. Second, does the platform report measurement-level and end-to-end performance in addition to conventional classifier metrics? R² and β characterize how consistently measurements track ground truth and preserve differences across the behavioral range, while end-to-end accuracy captures the cumulative performance of the complete pipeline. Third, is the demonstrated analytical performance sufficient for the intended application? The level of measurement fidelity appropriate for exploratory hypothesis generation may differ from that required to support a consequential decision (e.g. a go/no-go decision in drug discovery). Evaluating fitness for purpose before study initiation therefore requires considering both the conditions under which a platform has been validated and the level of analytical performance demonstrated under those conditions.

For developers of home-cage research platforms, the framework described here provides both a standard for analytical validation and a practical approach to ongoing platform development. First, build and maintain a stratified validation corpus that systematically represents the conditions under which the platform is intended to operate. Corpus adequacy is defined by demonstrable coverage rather than dataset size alone. Achieving that coverage is an ongoing process. LENS currently represents 80 out of 88 specified condition combinations, and continued collection is targeted toward underrepresented and newly encountered conditions. Second, use the validation corpus as an ongoing development tool rather than a one-time validation exercise. In our experience developing Envision against LENS, systematic evaluation against a representative, densely annotated corpus enabled performance limitations and edge cases to be identified proactively rather than only after they emerged during deployment. Continued random sampling of all operating conditions provides the opportunity to identify previously unrecognized edge cases as the platform is deployed across new studies and environments.

Third, report measurement-level and end-to-end analytical performance, alongside component-level metrics for each pipeline release. These metrics provide complementary information and give end users a more complete basis for evaluating whether a platform is fit for its intended application.

## CONCLUSION

The tools to answer fundamental biological questions and accelerate drug discovery continue to improve. For video-based home-cage research platforms to play the role they can play in that effort, the field needs agreed standards for what adequate validation looks like and how performance should be reported. The principles described here, a validation corpus that demonstrably covers intended operating conditions and challenging cases, dense annotation, and performance reported as measurement fidelity (R^2^ and β) and end-to-end accuracy alongside conventional metrics, are offered as a starting point for the community to adopt, adapt, and build upon. The goal is not to define a final standard but to start one and to demonstrate, through our experience with LENS and Envision, that building using these principles is both achievable and enables better characterization of platform performance. Such standards would give researchers and developers a shared language for evaluating fitness for purpose.

## MATERIALS AND METHODS

### LENS annotation protocol

Ground truth annotation for LENS was performed using a custom annotation platform. At the time of this analysis, LENS contained 318 minutes of annotated video sampled across the operating conditions described in Figure 1. Each annotated video frame received a bounding box and individual identity label, and every annotated second received an explicit behavioral classification label.

### Behavioral label definitions

Each label category was defined by a written operational definition specifying the observable criteria for label assignment, including what the mouse must be doing, what distinguishes the behavior from visually similar alternatives, and how ambiguous or transitional cases should be handled. Operational definitions were established prior to annotation and formed the basis of annotator training. Annotation included mouse detection (bounding box), individual identity, and six behavioral categories: climbing, locomotion, active, inactive, feeding, and drinking. Supplementary Fig. 1 provides representative video frames and the corresponding operational definition for each behavioral category.

### Annotator training and qualification

Seven annotators contributed to LENS. Each completed a standardized training protocol covering the operational definitions and decision rules for all label categories and was required to demonstrate κ ≥ 0.85 agreement with a held-out gold-standard reference set before contributing labels to the corpus independently. Annotators were not required to have prior expertise in mouse behavior but were required to meet the qualification threshold before labeling.

### Label agreement and adjudication

For behavioral classification, annotators worked in batches of 550 seconds, within which a fixed proportion of seconds were presented twice to enable continuous intra-rater reliability monitoring. Every labeled second was reviewed independently by a minimum of two annotators. Where both annotators agreed, the label was accepted directly into the corpus. Where annotators disagreed, a third annotator with domain expertise reviewed the clip and provided an adjudicated label; adjudicated labels were flagged in the corpus provenance record. In practice, adjudication was required for approximately 1–3% of labeled time — 5 to 20 seconds per 550-second batch — consistent with the expectation that well-specified operational definitions should resolve most cases at the two-annotator stage.

### Inter-rater and intra-rater reliability

Inter-rater reliability was computed using Cohen’s κ across all annotator pairs for each label category. Raw percent agreement was not used as the primary reliability metric, as it inflates apparent reliability for imbalanced behavioral classes — rare behaviors such as drinking can yield high apparent agreement simply by defaulting to the majority class. Intra-rater reliability was computed per annotator from the duplicate clips embedded within each annotation batch. Annotators whose intra-rater κ fell below 0.90 were required to complete requalification before contributing additional labels. Label categories where inter-rater κ fell below 0.80 triggered review of the operational definition rather than acceptance of unreliable labels into the corpus.

### Annotation provenance

The identity of each annotator, their label for each second, and whether the label was accepted by two-annotator agreement or required adjudication were recorded and retained as metadata in the corpus provenance record. This record serves two operational purposes. First, it enables targeted corpus correction: if annotator error or inconsistency in operational definition is identified after labels have been incorporated into the corpus, per-label provenance allows the affected labels to be identified and re-adjudicated without invalidating unaffected annotations. Second, it enables retrospective characterization of annotation difficulty by category. Adjudication rates can identify categories with greater annotator disagreement, providing an empirical indicator of potentially ambiguous boundaries and areas where operational definitions may require further refinement.

### Performance analysis

All metrics described below were calculated directly from LENS validation dataset made available^27^. Measurement fidelity of behavioral classifiers was assessed by ordinary least squares regression of platform-generated behavioral proportion against human-labeled ground truth proportion at one-minute resolution across all annotated clips in LENS. For each behavioral category and each one-minute clip, ground truth and predicted prevalence were computed using only the seconds within that clip for which both the ground truth and predicted labels were defined. Clips with five or fewer overlapping seconds were excluded from that behavior’s regression. The coefficient of determination (R^2^) and regression slope (β) were calculated separately for each behavioral category.

Detection accuracy was calculated as the proportion of ground-truth-tracked mouse seconds for which the platform assigned a bounding box and identity. Identity accuracy was calculated as the proportion of platform-assigned identities that matched ground truth, conditioned on an identity having been assigned. End-to-end accuracy was defined as the proportion of annotated mouse-seconds for which detection, individual identity assignment, and behavioral classification were simultaneously correct. Scoring was restricted to mouse-seconds with an assigned identity and a defined ground-truth behavioral state. A second was also scored as correct when predicted identity did not match ground truth, but both ground truth and prediction agreed the mouse was huddling.

Occlusion rate was calculated as the proportion of mouse-seconds with no ground truth tracking box present due to full occlusion (e.g. under nesting material or by other mice) out of all possible mouse-seconds in LENS. Partial occlusion was not assessed. Behavioral transitions were quantified from the ground truth annotations by assigning each one-second interval within a clip to a single behavioral class including huddling or one of the four-way activity classifiers (climbing, locomotion, active, inactive). A transition was counted when two consecutive seconds both had a defined class and that class differed without bridging across undefined seconds.

### LPS pharmacological challenge study

The pharmacological challenge study used 8-week-old male BALB/cJ mice (The Jackson Laboratory, stock no. 000651) housed three per cage under a standard 12:12 light cycle (Light: 06:00-18:00; Dark: 18:00-06:00), with 3 cages per treatment group. Cage location was blocked using a Latin square layout, so each condition sits in each rack row and column once.

Lipopolysaccharide (LPS; *Escherichia coli* serotype O111:B4; Sigma-Aldrich, catalog no. L2630) was administered intraperitoneally at a dose of 0.3 mg/kg and a dosing volume of 10 mL/kg at approximately 11:45 on Day 0 (n = 12). Vehicle-treated controls (n = 15) received an equivalent volume of saline. The order of dosing and weighing each mouse was random. Formal randomization of treatment groups was not used. Treatment groups were assigned by cage using cages of 3 mice already formed before the start of the experiment. In mixed cages, the black ear tagged mouse received LPS. Continuous behavioral monitoring was conducted using Envision for 7 days before and 7 days after treatment. The analyses reported here focus on the 24 hours before and 24 hours after dosing, which capture the stable baseline and the acute large post-LPS response. Investigators were not blinded to treatment group; behavior was scored automatically by Envision with no manual scoring. All animal work was approved by The Jackson Laboratory Institutional Animal Care and Use Committee (AUS 14010).

The study included both uniform- and mixed-treatment cage configurations. In uniform-treatment cages, all three socially housed mice received the same treatment (vehicle or LPS). In mixed-treatment cages, one of the three mice received LPS while the remaining two received vehicle. Although mixed-treatment housing is not a standard experimental design, it was included here to provide a stringent test of individual-level measurement performance by requiring the platform to maintain animal identity and accurately quantify the behavior of an LPS-treated mouse in the presence of untreated cage mates exhibiting different behavioral states.

The same source video was processed using two pipelines to evaluate the effect of analytical performance on the resulting behavioral measurements. The component-level pipeline was selected and optimized using conventional performance metrics applied independently to detection, individual identification, and behavioral classification. The LENS-guided pipeline incorporated evaluation against the LENS corpus using analytical performance metrics, including R^2^ and β, together with end-to-end performance of the complete pipeline. Because both pipelines were applied to the same source video, differences in the resulting behavioral measurements reflect differences in performance rather than differences in the underlying biological experiment.

### Statistical analysis

Statistical analysis used a linear mixed-effects model, fit in Python using statsmodels^28^, with group, period, and their interaction as fixed effects and animal as a random intercept (value ∼ group × period + (1|animal)). Hourly per-mouse measurements were used as the unit of analysis. The group × period interaction tested whether the change from the pre-treatment to post-treatment period differed between groups; a negative β indicates a greater decrease from pre- to post-treatment relative to the control group. Post hoc hourly comparisons were performed using Welch t-tests with Benjamini–Hochberg false discovery rate correction applied separately within dark and light cycles. No mice or data points were excluded from analysis.

Exploratory sample-size estimates were calculated using the Lehr approximation for two-sample comparisons at 80% power and α = 0.05, using per-mouse post-treatment dark-cycle means and the observed effect sizes and variability. These estimates were used to characterize the potential influence of measurement performance on statistical efficiency only and should not be interpreted as recommended experimental group sizes.

## DATA AVAILABILITY

The data and code supporting this study are available in two Zenodo records, with the data released under a CC BY 4.0 license and the code under an MIT license. The LENS record^27^ contains the ground truth, the Envision predictions and all associated metadata, comprising stratification metadata; per-mouse, per-second detection, identification and behavior; and per-minute ground-truth and Envision-generated behavior percentages. The LPS record^29^ contains the case-study data: hourly per-mouse measurements from both analysis pipelines, with treatment, cage and period assignments.

## CODE AVAILABILITY

The code used to generate all reported results is available in the same two Zenodo records as the data^27,29^ under an MIT license. Each record contains Jupyter notebooks with executed outputs, an HTML export of each notebook so the results can be inspected without re-running the analysis, and a README describing the files and how to reproduce the results. The Envision detection, identification and behavioral classification algorithms are proprietary and are not included; they are not required to reproduce the reported metrics.

## AUTHOR CONTRIBUTIONS

Conceptualization: L.S. Data curation: L.S., J.P.O., J.L.O., M.R. Formal analysis: L.S., J.P.O., J.L.O., M.R. Investigation: N.B.-P. Methodology: N.B.-P. Project administration: N.B.-P. Software: J.P.O., J.L.O., M.R. Validation: L.S. Visualization: L.S. Writing – original draft: L.S., N.B.-P. Writing – review & editing: L.S., K.G., C.F., N.B.-P.

## ACKNOWLEDGEMENTS

We thank Vivek Kumar and members of the Kumar Lab for their contributions to the LPS study: Vivek Kumar for study design; Madison Raza for providing dilutions and logistical support; Yehya Barakat for preparing the stock solutions; and Jacob Beierle, Marina Santos, and Fionna Kennedy for assisting with dosing. We also thank Morganne Farley for assisting with dosing.

