## Supplemental Figure 1 for "A framework for performance validation in video-based computer vision platforms for home-cage research"


**Climbing**

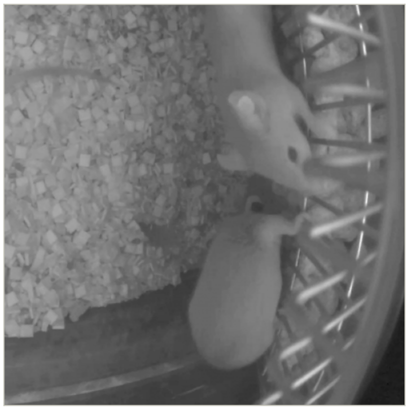

Classified when all four paws are off the cage floor at any point during the 1-second interval (e.g., hanging from the wire bar feeder or water bottle), regardless of other behaviors occurring.

**Locomotion**

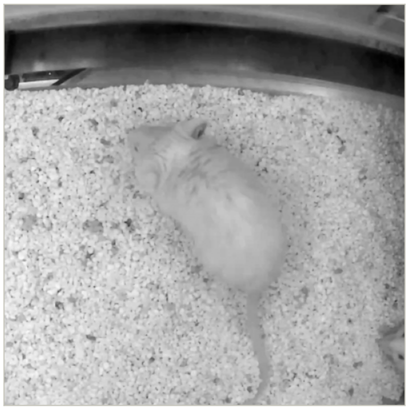

Classified when the mouse’s paws lift off the floor, resulting in movement from one location to another (e.g., forward movement, backward movement, or turning). Locomotion is only assigned when climbing is not occurring.

**Active**

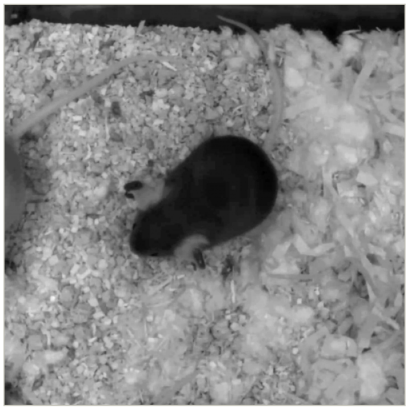

Applied when the mouse is engaged in movement or interaction that results in minor movement without displacement across the cage. This includes behaviors such as grooming, rearing, feeding, drinking, nesting activity, or interaction with another animal. Mice that are locomoting or climbing are not active.

**Inactive**

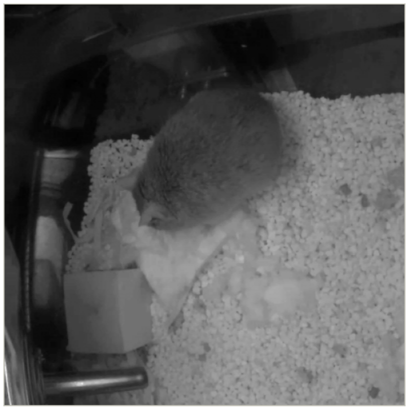

Assigned when the mouse is alone (not in a huddle) and completely still for an entire 1-second interval, with movement limited to respiration.

**Feeding**

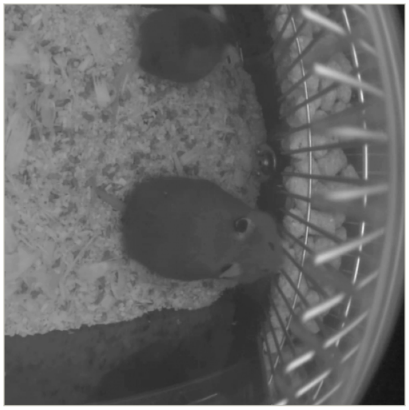

The mouse’s snout is in contact with food pellets or positioned within or between the feeder bars near the food line of the food hopper. Food pellets do not need to visibly move for feeding to be detected. Eating that occurs away from the food hopper (e.g., food placed on the cage floor) is not detected as feeding.

**Drinking**

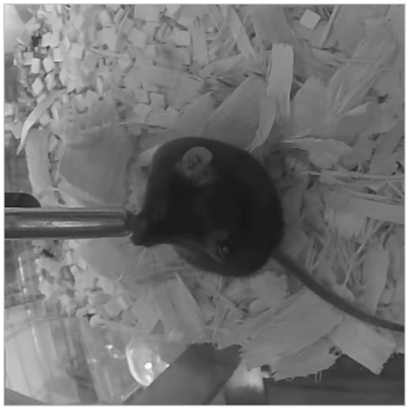

The mouse’s face is positioned at the water lixit and rhythmic drinking motion is detected. The tongue and lixit tip do not need to be visible.

**Supplementary Fig. 1 | Representative frames and operational definitions for LENS behavioral labels.** Example video frames and the written operational definition used for annotation of each of the six behavioral categories: climbing, locomotion, active, inactive, feeding and drinking.
